# Cortical representation of paretic leg muscles and flexion-extension patterns of muscle co-excitation during walking: A motor mapping pilot study

**DOI:** 10.64898/2026.12.02.770855

**Authors:** Shraddha Srivastava, Jasmine J. Cash, Bryant A. Seamon, John H. Kindred, Kirstin-Friederike Heise, Mark G Bowden, Steven A. Kautz

## Abstract

**Background:** Abnormal co-excitation of normally independent muscle groups or modules during walking is often seen in persons with stroke, possibly due to the altered cortical connectivity. Stroke survivors often have fewer modules (two or three instead of typically observed four) associated with poor walking ability. In the current study we hypothesized that stroke survivors with fewer modules will have a greater contralesional cortical representation of paretic leg muscles suggesting a compensatory increase in the contralesional motor control following damage to ipsilesional motor pathways.

**Methods:** Five healthy controls and eight stroke survivors were included in the study. We used Transcranial Magnetic Stimulation (TMS) derived motor mapping during standing to evaluate the cortical representation of eight paretic and eight non-paretic leg muscles, where peak-to-peak motor evoked potential (MEP) amplitudes from 10 stimuli were used to obtain center of gravity (CoG) for each muscle. CoG is the amplitude-weighted center of motor map position relative to the vertex. Surface Area (SA) was defined as the area where ≥5 MEPs were elicited for each muscle. We used non-negative matrix factorization for module analysis. Analysis of covariance was conducted to evaluate the relationship of number of modules with paretic and non-paretic muscle CoG and SA.

**Results:** Paretic Tibialis Anterior (*p = .025*), and Vastus Medialis (*p = .016*) CoG differed across groups, with significantly greater contra-lesional shift in individuals with two-modules i.e., most impaired individuals compared with healthy controls. Furthermore, the two-module group demonstrated greater lateral shift in the cortical representations of the non-paretic Tibialis Anterior (*p = .029*), Soleus (*p = .020*) and Rectus Femoris (*p = .007*) compared with healthy controls. Persons with two-modules also showed larger SA for the paretic Tibialis Anterior (*p = .035*), Medial Hamstrings (*p = .034*) and non-paretic Medial Gastrocnemius (*p = .018*) compared with healthy controls.

**Conclusion:** TMS motor mapping during standing is a feasible approach for examining cortical reorganization after stroke. Our preliminary findings suggest greater contra-lesional involvement and a larger SA in individuals with severe impairment and two-module pattern, although larger studies are needed to confirm these findings and determine their implications for targeted neuromodulation.

## 1. INTRODUCTION

Stroke survivors often present with abnormal muscle coordination and impaired walking ability. Previous studies have shown that muscle activity patterns during walking can be evaluated by decomposing the individual muscle EMG patterns into a smaller number of modules (groups of muscles coexcited with fixed weighting and the same timing) in healthy and stroke population. Module analysis is more informative of task-specific muscle coordination compared to the Fugl-Meyer assessment for lower extremity (Bowden et al., 2010). Healthy persons use a small set of four independent modules that account for muscle activity in eight major muscles over a wide range of biomechanical functions at different walking speeds (Allen and Neptune, 2012, Neptune et al., 2009, McGowan et al., 2010). Previous work revealed that in hemiparetic walking after stroke modular complexity is usually reduced, i.e. the four modules merge into three or two modules, which is associated with suboptimal execution of the biomechanical functions leading to poorer walking performance (Clark et al., 2010, Srivastava et al., 2016, Lewallen et al., 2021). Improving modular complexity can improve walking ability after stroke (Routson et al., 2013). Recent findings from our lab suggest that impaired modular complexity is, in part, cortically driven (Srivastava et al., 2022). Therefore, one way to improve modular complexity could be cortical stimulation focused on improving connectivity of motor pathways involved in cortical control of modules.

The role of cortical neuromodulation in motor recovery following stroke may vary based on an individual’s impairment level. The conventional cortical stimulation approach focuses on interhemispheric competition model, aiming to rebalance interhemispheric interaction (IHI) by facilitating the ipsilesional and/or suppressing the contralesional primary motor cortex (M1), potentially improving motor function. Although this model initially demonstrated promise in studies with smaller sample sizes (Naoyuki et al., 2008, Emara et al., 2010), largre controlled trials have not improved upper-extremity outcomes beyond sham or rehabilitation alone with theta-burst stimulation (Talelli et al., 2012), navigated 1-Hz contralesional M1 rTMS (Edwards et al., 2023, Harvey et al., 2018), and bihemispheric tDCS.(Schlaug et al., 2025) A similar cortical stimulation approach has demonstrated improvement of lower extremity motor function in persons with chronic stroke in a preliminary study (Kakuda et al., 2013) and an unblinded randomized controlled trial (RCT) (Wang et al., 2012). However, both studies evaluated mild to moderately impaired persons with stroke, where the experimental group in the preliminary study had baseline gait speeds of 0.68±0.16m/s and the RCT had a speed of 0.89±0.34m/s. We showed in a pilot study that individual responses to a single session of cortical stimulation to rebalance interhemispheric activity for leg motor recovery were contingent on the person’s cortical white matter integrity (Kindred et al., 2020). Similar findings have been observed in upper extremity motor recovery research (Bradnam et al., 2012). Rebalancing IHI, while promising, is not likely to be appropriate for all stroke survivors. Further understanding of specific mechanisms of recovery and patient-specific factors is needed to guide the selection of appropriate neuromodulation techniques for an individualized rehabilitation approach.

To improve modular complexity, facilitating ipsi-lesional corticospinal tract (CST) connectivity may be perfectly suited for some, while others may benefit from facilitating alternate motor pathways including ipsi-lesional or contra-lesional corticoreticular pathways (CRP). DiPino’s bimodal-balance recovery hypothesis (Di Pino et al., 2014) suggests that when the remaining motor network in the lesioned hemisphere (structural reserve) is largely preserved , recovery is thought to rely predominantly on ipsi-lesional mechanisms while contra-lesional influence may interfere with recovery consistent with the interhemispheric competition model. In contrast, when the structural reserve is low, contra-lesional motor cortices may support paretic movements, such as via alternate motor pathways. Our previous work on diffusion tensor imaging-based analysis revealed that substantial ipsi-lesional CRP or CST damage leads to a two-module pattern and poor walking ability with a trend towards increased compensatory contra-lesional CRP based control (Srivastava et al., 2022). Additionally, we found that in comparison to healthy persons, persons with stroke had increased resting-state functional connectivity between the ipsi-lesional supplementary motor area (SMA) and premotor regions that are often associated with CRP (Peng et al., 2024). These findings suggest that modular control may rely on an alternate compensatory mechanism within the motor network following damage to the primary pathways (Srivastava et al., 2022, Peng et al., 2024). Further experimental investigation is needed to test the bimodal-balance recovery hypothesis for leg motor recovery.

The ability of the bimodal-balance recovery hypothesis to effectively stratify patients for different stimulation approaches has been evaluated for upper extremity motor recovery (Lin et al., 2025); however, it remains unknown whether patients can be stratified based on this hypothesis for leg motor recovery. Upper extremity motor recovery studies revealed that persons with moderate to severe impairment may benefit from facilitating ipsi-lesional (Unger et al., 2023) and contra-lesional premotor cortex rather than inhibiting contra-lesional M1 (Sankarasubramanian et al., 2017a). Understanding the relationship between cortical control of leg muscles and locomotor impairment will help establish a similar framework for clinicians to identify patient-specific neuromodulation targets that improve modular control during walking in persons with stroke. In the current study, we hypothesize that fewer modules will be associated with greater contra-lesional compared to ipsi-lesional M1 representation of paretic leg muscles.

## 2. MATERIALS AND METHODS

The research database registry of the Center of Biomedical Research Excellence in Stroke Recovery at Medical University of South Carolina (IRB approved for data sharing Pro# 37803) was queried for persons with stroke who were >18 years of age and were >6 months post-stroke. All participants signed a written informed consent approved by the Institutional Review Board at the Medical University of South Carolina for a separate study-specific protocol (Pro# 111026). Twelve participants were recruited for this study and screened for a history of seizures, medications that could lower seizure threshold, a history of brain injury or central nervous system disease other than stroke, the presence of a cardiac pacemaker or other implanted device such as a deep brain stimulator, pre-existing neurological disorders, and severe arthritis or orthopedic conditions that limit their walking ability. We also recruited five healthy controls.

### Neurophysiological assessments

Lower extremity surface electromyography (EMG) during standing were recorded bilaterally from the medial gastrocnemius (MG), soleus (SO), tibialis anterior (TA), rectus femoris (RF), vastus medialis (VM), lateral hamstrings (LH), medial hamstring (MH), and gluteus medius (GM) at sampling rate of 5000 Hz. Using a dual-top force plate at sampling rate of 5 Hz (AMTI, Watertown, MA, USA), we instructed participants to equally distribute their weight between their paretic and non-paretic legs. We provided visual feedback of participants’ weight distribution as two bars. When weight was evenly distributed (+/-5% body weight) the bars were displayed as the same color. If weight was shifted to one side, that bar would increase in height and change color if outside the specified range. Surface EMG of paretic TA for persons with stroke and right TA for healthy persons was used to record the response to single-pulse TMS delivered via a double-cone coil powered by two Magstim M200^2^ stimulators connected by a BiStim^2^ module operating in simultaneous discharge mode with an anterior-posterior current direction (The Magstim Company Limited, UK; Sinclair et al., 2006). The response was represented by the presence of a measurable motor evoked potential (MEP) (i.e., amplitude >50 μV). A 7-by-7 grid was centered over participants’ T1-weighted Magnetic resonance imaging (MRI) for neuronavigation (Brainsight, Rogue Research, CAN). The motor threshold of the paretic/right TA muscle was determined while standing with the double-cone coil positioned over the vertex. Ten stimulations at 120% of motor threshold intensity were delivered to each grid point in a randomized order. This protocol was based on our previous published methods for assessment of leg muscles in the stroke population during standing (Kindred et al., 2021). EMG responses to TMS pulses at each grid point at the motor threshold of the paretic/right TA muscle were recorded for each muscle bilaterally.

Peak-to-peak MEP amplitudes were averaged over 10 stimulations to obtain the center of gravity (CoG) for each muscle using NeuroMeasure (Gerber et al., 2019). The CoG is a well-established measure for characterizing a motor map (Thickbroom et al., 1999). CoG position is the amplitude-weighted center of the cortical representation for a muscle relative to the vertex. For CoG on the right and left relative to the vertex (CoG_R-L_), values less than zero would represent right hemisphere cortical representation, whereas a CoG_R-L_ value greater than zero would represent left hemisphere cortical representation. For CoG anterior and posterior relative to the vertex (CoG_A-P_), values less than zero would represent posterior cortical representation, whereas a CoG_A-P_ value greater than zero would represent anterior cortical representation. Surface Area (SA) was defined as the area covered by all the grid squares where at least 5 MEP responses to 10 stimuli were elicited for each muscle.

### Neuromechanical assessments

EMG data from paretic MG, SO, TA, RF, VM, LH, MH, and GM were collected during three 30-second trials of walking at self-selected speed on a treadmill at a sampling rate of 2000 Hz. EMG data were high-pass filtered (40 Hz) with a zero-lag fourth-order Butterworth filter, demeaned, rectified, and low-pass filtered (4 Hz) with a zero-lag fourth-order Butterworth filter, and normalized to the gait cycle (0-100%). Nonnegative matrix factorization (NNMF) was used to extract modules from the paretic leg for each participant using post-processed EMG signals. Custom-written MATLAB scripts were used for EMG post-processing following our previous methods (Clark et al., 2010, Bowden et al., 2010).

### Statistical Analysis

Complete data from n=8 were used in the analyses. One participant was excluded due to the absence of MEPs for the paretic TA, or SO and data from two participants were excluded due to the presence of bilateral stroke lesions revealed with MRI analysis. One participant withdrew from the study due to discomfort unrelated to the study protocol, and we did not collect gait data on them, so they were not included in analysis. For one out of eight participants, MEPs could not be elicited from the paretic TA, and the paretic SO was therefore used instead to determine the motor thershold. Analysis of covariance (ANCOVA) was conducted to evaluate the relationship of number of modules with paretic TA CoG_R-L_ (primary outcome measure) between persons with two modules (Stroke_2Modules_), more than two modules (Stroke_3&4Modules_), and neurologically intact controls, controlling for age of the participants. A post-hoc Bonferroni-adjusted pairwise comparison was performed to determine which means are different. ANCOVA was also used to test the differences in secondary outcomes including CoG_R-L_, CoG_A-P_ and SA for paretic (right for healthy) and non-paretic (left for healthy) MG, SO, TA, RF, VM, LH, MH, GM between Stroke_2Modules,_ Stroke_3&4Modules,_ and healthy controls. For this statistical comparison, all right hemisphere CoG data were flipped to the left for group analysis, so that all persons with stroke appeared to have a lesion of the left hemisphere. Negative values for CoG_R-L_ would suggest a contra-lesional or right hemisphere shift and values closer to zero and negative values for CoG_A-P_ would suggest a posterior shift relative to healthy persons. Significance was defined as *p* ≤ 0.05.

## 3. RESULTS

There were no outliers in the data, data were normally distributed as assessed by the Shapiro-Wilk test (*p* ≥ 0.05), and homogeneity of variances was not violated as assessed by Levene’s Test for Equality of variance (*p* ≥ 0.05). NNMF based analysis revealed two persons with stroke who had two modules, five persons with stroke who had three modules, and one person with stroke who had four modules. Degrees of freedom varied across outcomes because measurable responses to stimulation were not obtained from each muscle in all participants. Demographics and clinical characteristics of participants with stroke are described in Table 1. We also recruited one female and four male healthy individuals (47±8.2 years).

**Table 1.**
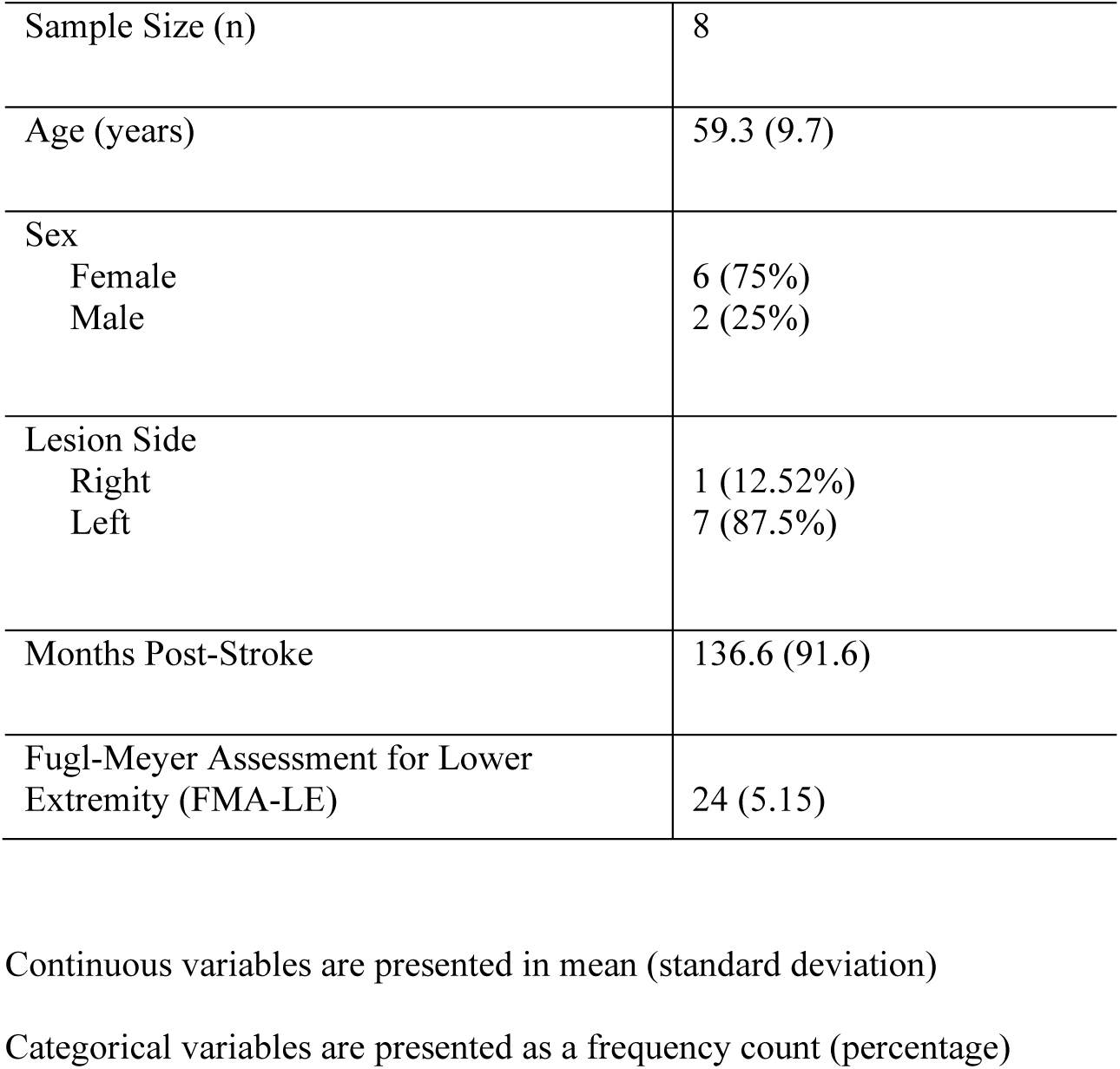
SUMMARY DATA FOR STROKE PARTICIPANT DEMOGRAPHICS.

Contralesional reorganization of the paretic TA and VM motor representation was most pronounced in persons with more severely impaired, two modules pattern. We found that there was a significant difference in CoG_R-L_ between groups (Controls = 12.85 mm; Stroke_2Modules_ = -8.18 mm; Stroke_3&4Modules_ = -0.12 mm); F (2,8) = 6.10, *p* = .025, *ƞ_p_*^2^ = .60. Negative CoG_R-L_ value for persons with stroke suggests a contra-lesional representation of TA after stroke. Post hoc Bonferroni tests revealed significant differences between persons with severely impaired module patterns i.e., Stroke_2Modules,_ and controls (*95% CI [2.15, 56.34], p* = .035), (fig. 1a), suggesting a greater contra-lesional shift of the CoG_R-L_ in persons with two-module pattern as compared to healthy controls for our primary outcome measure i.e., paretic TA. However, there were no significant group differences between controls and Stroke_3&4Modules_ or between Stroke_2Modules_ and Stroke_3&4Modules_. We found similar results for paretic VM (Controls = 14.10 mm; Stroke_2Modules_ = - 3.99 mm; Stroke_3&4Modules_ = 4.8 mm); F (2,8) = 7.33, *p* = .016, *ƞ_p_*^2^ = .64. Post hoc Bonferroni tests revealed significant differences between Stroke_2Modules_ and controls (*95% CI [4.05, 35.90], p* = .016), (fig. 1b). Additionally, overall model was significant for paretic GM (Controls = 17.31 mm; Stroke_2Modules_ = -6.66 mm; Stroke_3&4Modules_ = 0.29 mm), *p* = .011, and for paretic RF (Controls = 15.69 mm; Stroke_2Modules_ = -2.81 mm; Stroke_3&4Modules_ = 2.68 mm), *p* = .016; but after controlling for age we did not find significant between group differences. All reported values are raw values; age-adjusted values are reported in Table 2.

**Figure 1.**
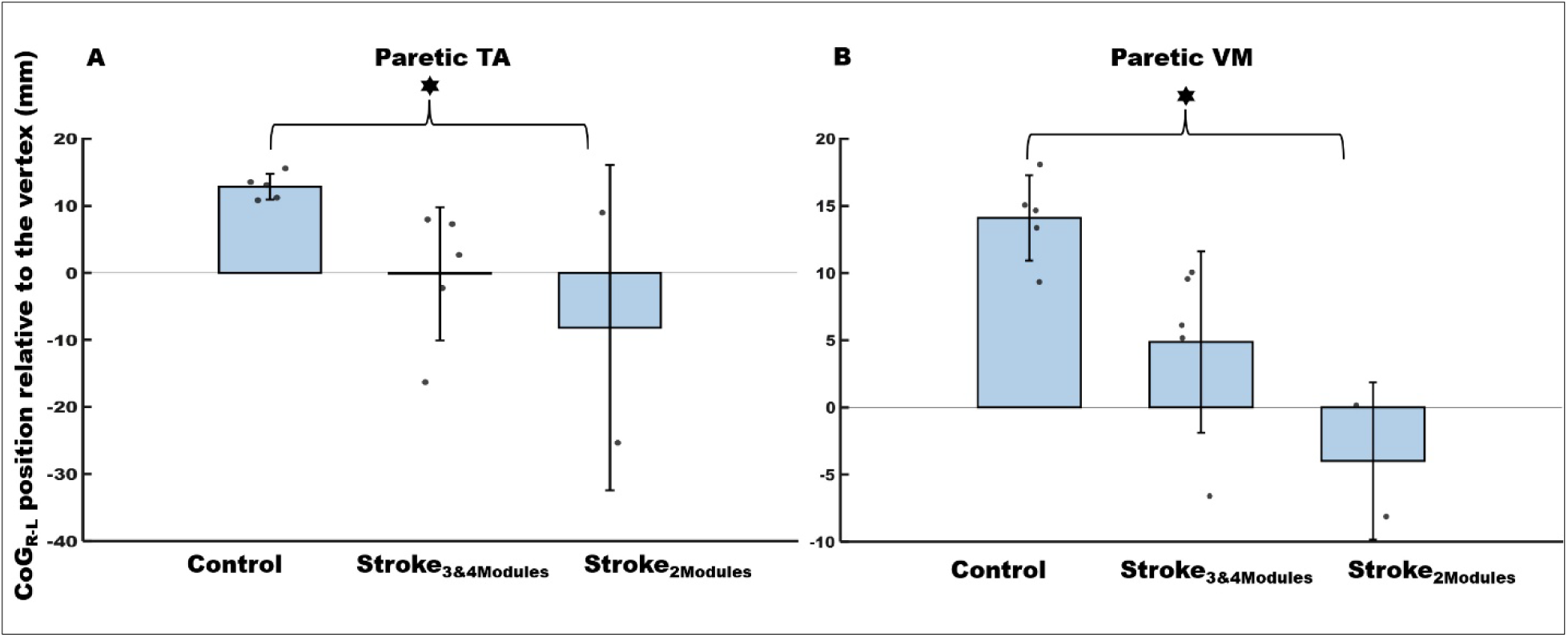
Comparisons of CoG_R-L_ position relative to the vertex for a) Paretic TA; b) Paretic VM between Controls, Stroke_3&4Modules_ group and Stroke_2Modules_ group. Bar graph represents mean ± standard deviation for each group. Each dot within a bar graph represents CoG_R-L_ position of a participant in the group. All differences between means with p<0.05 are indicated (*). A negative CoG_R−L_ value for the paretic muscles indicates right-hemisphere, i.e., contra-lesional shift in cortical representation.

**Table 2.** DESCRIPTIVE STATISTICS FOR CoG_R-L_ OF PARETIC LEG.

| **Outcome** | **Group** | **Raw Mean (SD)** | **Age-Adjusted Mean (SE)\*** |
|---|---|---|---|
| **Paretic TA** | Controls | [12.85 (1.9)] | [17.47 (4.8)] |
|  | Stroke<sub>2Modules</sub> | [-8.18 (24.2)] | [-11.77 (6.8)] |
|  | Stroke<sub>3&4Modules</sub> | [-0.12 (9.9)] | [-3.31 (4.5)] |
| **Paretic VM** | Controls | [14.10 (3.1)] | [15.16 (2.8)] |
|  | Stroke<sub>2Modules</sub> | [-3.99 (5.8)] | [-4.81 (4.0)] |
|  | Stroke<sub>3&4Modules</sub> | [4.80 (6.7)] | [4.13 (2.6)] |
| **Paretic GM** | Controls | [17.31 (2.8)] | [15.94 (3.2)] |
|  | Stroke<sub>2Modules</sub> | [-6.66 (†)] | [-4.07 (6.4)] |
|  | Stroke<sub>3&4Modules</sub> | [0.29 (5.7)] | [1.02 (2.6)] |
| **Paretic RF** | Controls | [15.69 (1.7)] | [14.26 (3.0)] |
|  | Stroke<sub>2Modules</sub> | [-2.81 (†)] | [0.35 (6.7)] |
|  | Stroke<sub>3&4Modules</sub> | [2.68 (6.8)] | [3.48 (2.5)] |

Continuous variables are presented as raw mean (SD) and age-adjusted mean (SE).
\*Adjusted for covariate: [Age = 54.5].
<sup>†</sup>We did not get a response for GM and RF in one of the two participants of Stroke<sub>2Modules</sub> group.

Persons with two module patterns showed a greater lateral shift in the contralateral cortical representation of non-paretic TA, SO and RF compared with healthy controls. Significant differences were seen between groups for CoG_R-L_ position of non-paretic TA (Controls = -4.70 mm; Stroke_2Modules_ = -17.26 mm; Stroke_3&4Modules_ = -7.02 mm); F (2,9) = 5.36, *p* = .029, *ƞ_p_*^2^ = .54.

Post hoc Bonferroni tests revealed significant differences between Stroke_2Modules_ and controls (*95% CI 1.12, 26.86], p* = .033), (fig. 2a). Significant differences were also seen between groups for CoG_R-L_ position of non-paretic SO (Controls = -2.10 mm; Stroke_2Modules_ = -12.62 mm; Stroke_3&4Modules_ = -7.95 mm); F (2,9) = 6.24, *p* = .020, *ƞ_p_*^2^ = .58. Post hoc Bonferroni tests revealed significant differences between Stroke_2Modules_ and controls (*95% CI 1.70, 27.75], p* = .027), (fig. 2b). We also found similar results for RF (Controls = -4.64 mm; Stroke_2Modules_ = -18.95 mm; Stroke_3&4Modules_ = -8.27 mm); F (2,8) = 9.71, *p* = .007, *ƞ_p_*^2^ = .70. Post hoc Bonferroni tests revealed significant differences between Stroke_2Modules_ and controls (*95% CI [5.92, 31.67], p* = .007), (fig. 2c). Note that non-paretic, i.e., left leg muscles have a negative CoG_R-L_, demonstrating a right hemisphere i.e., contra-lateral cortical representation same as controls. However, a significantly larger negative CoG_R-L_ could suggest a reorganization of cortical control for non-paretic muscles on the contra-lateral hemisphere resulting in a further lateral shift of CoG_R-L_ in Stroke_2Modules._ Although we did not see significant differences between groups for other non-paretic muscles, all muscles appeared to have a more negative CoG_R-L_, suggesting a more lateral representation post-stroke. All reported values are raw values; age-adjusted values are reported in Table 3. Additionally, no significant between-group differences were seen for CoG_A-P_ position of paretic and non-paretic muscles.

**Figure 2.**
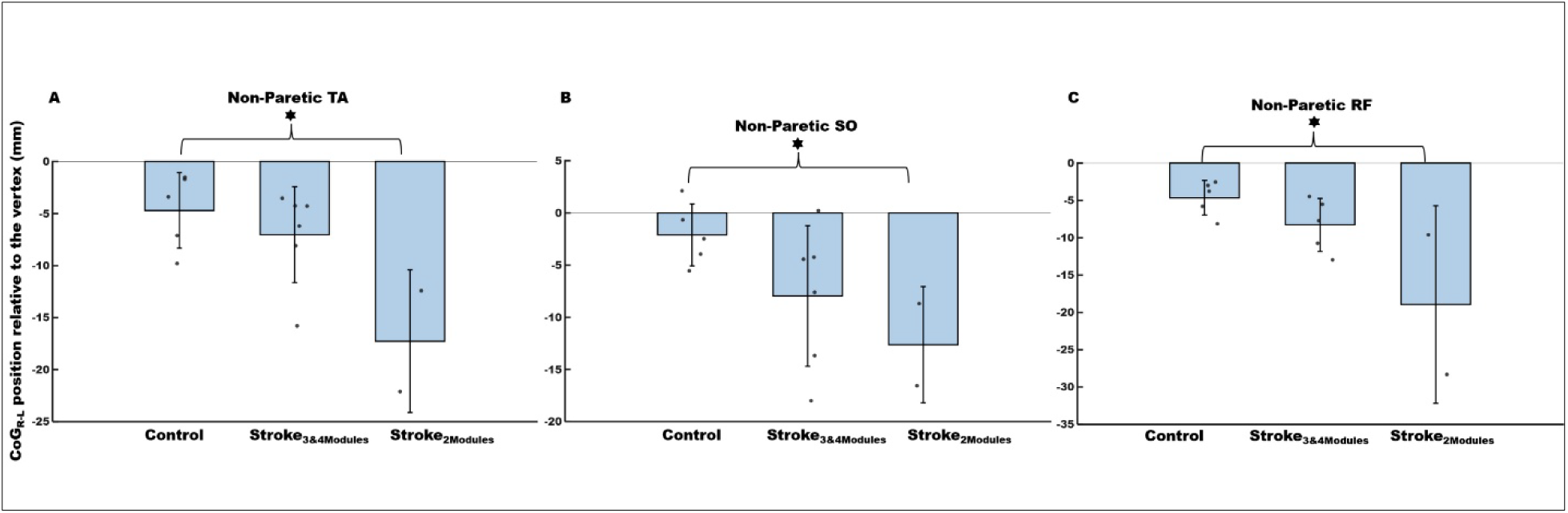
Comparisons of CoG_R-L_ position relative to the vertex for a) Non-paretic TA; b) Non-paretic SO; c) Non-paretic RF between Controls, Stroke_3&4Modules_ group and Stroke_2Modules_ group. Bar graph represents mean ± standard deviation for each group. Each dot within a bar graph represents CoG_R-L_ position of a participant in the group. All differences between means with p<0.05 are indicated (*). A negative CoG_R−L_ value for the non-paretic muscles indicates right-hemisphere, i.e., contra-lesional cortical representation similar to controls.

**Table 3.** DESCRIPTIVE STATISTICS FOR CoG_R-L_ OF NON-PARETIC LEG.

| **Outcome** | **Group** | **Raw Mean (SD)** | **Age-Adjusted Mean (SE)\*** |
|---|---|---|---|
| **Non-Paretic TA** | Controls | [-4.70 (3.6)] | [-3.96 (2.32)] |
|  | Stroke<sub>2Modules</sub> | [-17.26 (6.8)] | [-17.95 (3.43)] |
|  | Stroke<sub>3&4Modules</sub> | [-7.02 (4.6)] | [-7.40 (1.97)] |
| **Non-Paretic SO** | Controls | [-2.10 (2.9)] | [.06 (2.35)] |
|  | Stroke<sub>2Modules</sub> | [-12.62 (5.5)] | [-14.66 (3.47)] |
|  | Stroke<sub>3&4Modules</sub> | [-7.95 (6.7)] | [-9.08 (2.00)] |
| **Non-Paretic RF** | Controls | [-4.64 (2.3)] | [-2.11 (2.3)] |
|  | Stroke<sub>2Modules</sub> | [-18.95 (13.2)] | [-20.91 (3.2)] |
|  | Stroke<sub>3&4Modules</sub> | [-8.27 (3.5)] | [-10.01 (2.1)] |

Continuous variables are presented as raw mean (SD) and age-adjusted mean (SE).
\*Adjusted for covariate: [Age = 54.5].

Persons with two module patterns showed a greater surface area for paretic TA, paretic MH and non-paretic MG compared with healthy controls. The surface area for paretic TA (Controls = 4139.57mm^2^; Stroke_2Modules_ = 5484.08 mm^2^; Stroke_3&4Modules_ = 6071.39 mm^2^); F (2,8) = 5.23, *p*= .035, *ƞ_p_*^2^ = .56, and paretic MH (Controls = 3636.97mm^2^; Stroke_2Modules_ = 9728.99 mm^2^; Stroke_3&4Modules_ = 6180.37 mm^2^); F (2,8) = 5.32, *p* = .034, *ƞ_p_*^2^ = .57, was significantly different between groups. Post hoc Bonferroni tests revealed significantly larger SA for Stroke_3&4Modules_ compared to controls for paretic TA (*95% CI [-4909.37, -162.53], p* = .037), (fig. 3a) and larger SA for Stroke_2Modules_ compared to controls for paretic MH (*95% CI [-12765.29, -503.61], p* = .034), (fig. 3b). Overall model was significant for VM (Controls = 4197.21 mm^2^; Stroke_2Modules_ = 7484.35 mm^2^; Stroke_3&4Modules_ = 6893.23 mm^2^), *p* = .010, but after controlling for age we did not find any significant between group differences. All reported values are raw values; age-adjusted values are reported in Table 4. Surface area for non-paretic MG (Controls = 3845.34 mm^2^; Stroke_2Modules_ = 10182.33 mm^2^; Stroke_3&4Modules_ = 7333.73 mm^2^); F (2,7) = 7.48, *p* = .018, *ƞ_p_*^2^ = .68, was significantly different between groups. Post hoc Bonferroni tests revealed significantly larger SA for non-paretic MG in Stroke_2Modules_ compared to controls (*95% CI [-16759.65, -661.05], p* = .035), and in Stroke_3&4Modules_ compared to controls (*95% CI [-8285.17, -411.44], p* = .032), (fig. 3c). Overall model was significant for non-paretic RF (Controls = 4687.43 mm^2^; Stroke_2Modules_ = 7545.44 mm^2^; Stroke_3&4Modules_ = 6357.25 mm^2^), *p* = .016; and non-paretic VM (Controls = 4375.50 mm^2^; Stroke_2Modules_ = 8071.36 mm^2^; Stroke_3&4Modules_ = 6659.05 mm^2^), *p* = .011, but after controlling for age no significant between group differences were found. All reported values are raw values; age-adjusted values are reported in Table 5.

**Figure 3.**
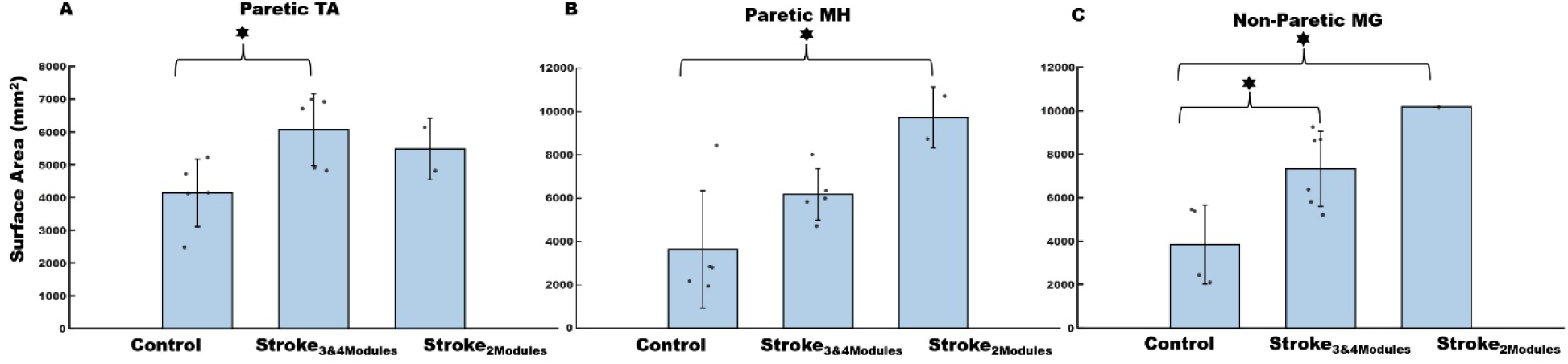
Comparisons of SA for a) Paretic TA; b) Paretic MH; c) Non-paretic MG between Controls, Stroke_3&4Modules_ group and Stroke_2Modules_ group. Bar graph represents mean ± standard deviation for each group. Each dot within a bar graph represents SA of a participant in the group. All differences between means with p<0.05 are indicated (*).

**Table 4.** DESCRIPTIVE STATISTICS FOR SA OF PARETIC LEG.

| **Outcome** | **Group** | **Raw Mean (SD)** | **Age-Adjusted Mean (SE)\*** |
|---|---|---|---|
| **Paretic TA** | Controls | [4139.57 (1030.59)] | [3782.04 (527.65)] |
|  | Stroke<sub>2Modules</sub> | [5484.08 (941.11)] | [5761.40 (746.45)] |
|  | Stroke<sub>3&4Modules</sub> | [6071.39 (1103.51)] | [6317.99 (489.97)] |
| **Paretic MH** | Controls | [3636.97 (2711.96)] | [3331.48 (1101.08)] |
|  | Stroke<sub>2Modules</sub> | [9728.99 (1399.56)] | [9965.94 (1557.68)] |
|  | Stroke<sub>3&4Modules</sub> | [6180.37 (1192.49)] | [6391.07 (1022.45)] |
| **Paretic VM** | Controls | [4197.21 (1695.38)] | [5642.93 (805.73)] |
|  | Stroke<sub>2Modules</sub> | [7484.35 (4640.26)] | [6362.97 (1139.85)] |
|  | Stroke<sub>3&4Modules</sub> | [6893.23 (1965.34)] | [5896.06 (748.19)] |

Continuous variables are presented as raw mean (SD) and age-adjusted mean (SE).
\*Adjusted for covariate: [Age = 54.5].

**Table 5.**
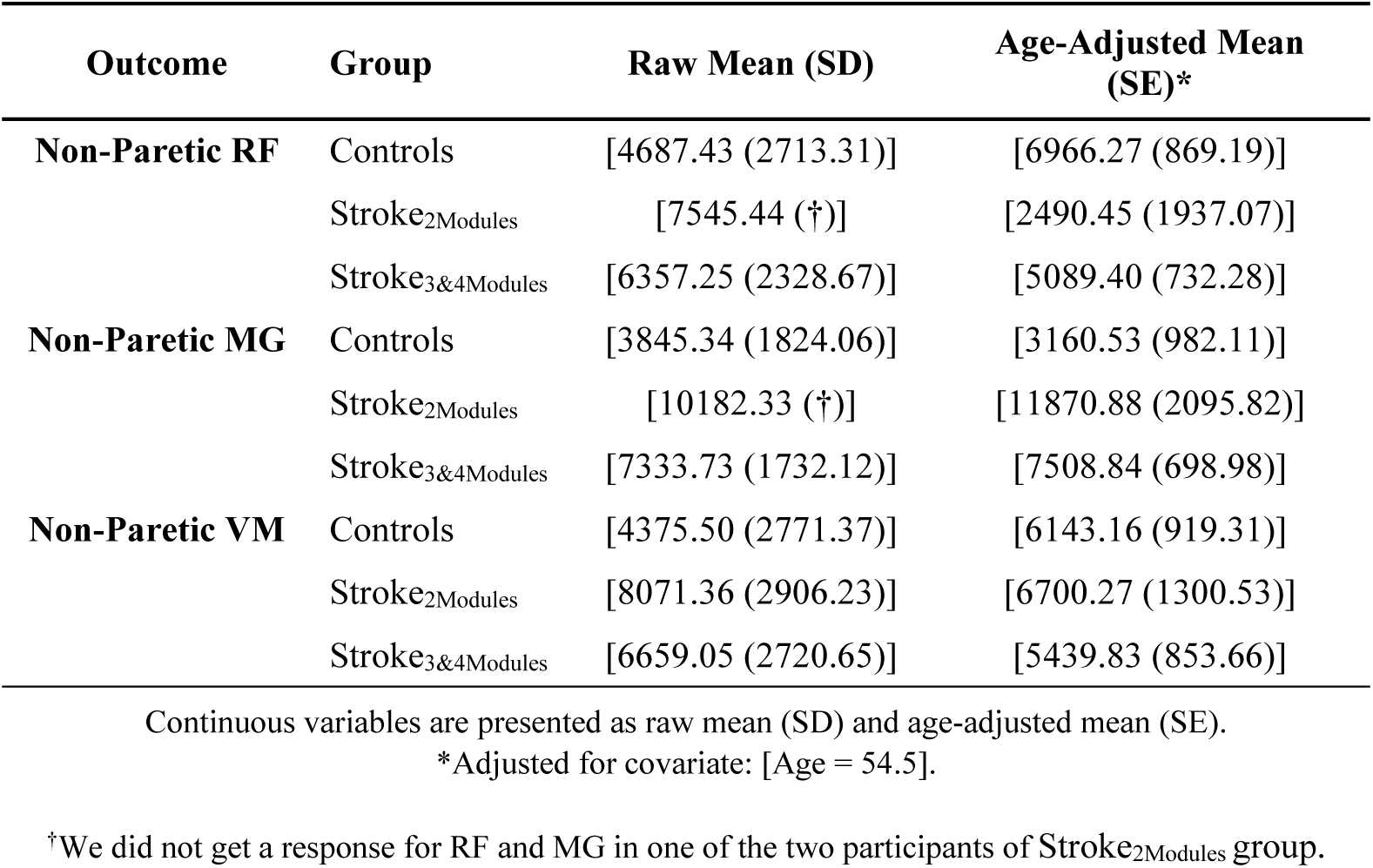
DESCRIPTIVE STATISTICS FOR SA OF NON-PARETIC LEG.

| **Outcome** | **Group** | **Raw Mean (SD)** | **Age-Adjusted Mean (SE)\*** |
|---|---|---|---|
| **Non-Paretic RF** | Controls | [4687.43 (2713.31)] | [6966.27 (869.19)] |
|  | Stroke<sub>2Modules</sub> | [7545.44 (†)] | [2490.45 (1937.07)] |
|  | Stroke<sub>3&4Modules</sub> | [6357.25 (2328.67)] | [5089.40 (732.28)] |
| **Non-Paretic MG** | Controls | [3845.34 (1824.06)] | [3160.53 (982.11)] |
|  | Stroke<sub>2Modules</sub> | [10182.33 (†)] | [11870.88 (2095.82)] |
|  | Stroke<sub>3&4Modules</sub> | [7333.73 (1732.12)] | [7508.84 (698.98)] |
| **Non-Paretic VM** | Controls | [4375.50 (2771.37)] | [6143.16 (919.31)] |
|  | Stroke<sub>2Modules</sub> | [8071.36 (2906.23)] | [6700.27 (1300.53)] |
|  | Stroke<sub>3&4Modules</sub> | [6659.05 (2720.65)] | [5439.83 (853.66)] |

Continuous variables are presented as raw mean (SD) and age-adjusted mean (SE).
\*Adjusted for covariate: [Age = 54.5].
<sup>†</sup>We did not get a response for RF and MG in one of the two participants of Stroke<sub>2Modules</sub> group.

## 4. DISCUSSION

The results from the current study suggest reorganization of cortical representation of leg muscles after stroke. Persons with stroke who had a two-module pattern, i.e., severe impairment also had a more contra-lesional representation of paretic TA and paretic VM in comparison to healthy controls and those with more than two modules i.e., mild to moderate impairment. Note that additionally, for paretic GM and RF muscles the CoG_R-L_ was further toward the contralesional side for the Stroke_2Modules_ group than for either the Stroke_3&4Modules_ group or the controls. While only significant between groups in post-hoc tests for the TA and VM (likely due to the small sample size), it is nonetheless quite suggestive of increased contralesional shift by the Stroke_2Modules_ group. These data support our hypothesis that more severely impaired persons would likely rely more on their non-lesioned hemisphere post-stroke. Persons with two modules also had a larger surface area of paretic muscles in comparison to both healthy persons and those with more than two modules, likely due to more generalized CRP based control. These results agree with our previous work (Srivastava et al., 2022) suggesting a greater reliance on contra-lesional CRP in severely impaired persons post-stroke while those with moderate to mild impairment likely rely on ipsi-lesional CRP and CST connectivity with ipsi-lesional premotor and M1 based control. Results from the current study suggest that the first critical step to develop an individualized neuromodulation treatment should be to understand the altered connectivity post-stroke in regions associated with leg muscle activity patterns. TMS based motor mapping while standing is a feasible method to understand the individual response to cortical stimulation and can be used to evaluate changes in cortical control of leg muscles during walking.

The greater contralesional shift observed in individuals with two-module patterns, together with our previous diffusion imaging findings, suggests that severe motor impairment may be associated with greater involvement of contralesional CRP pathways in the control of the paretic leg. Previous animal literature has shown that after rehabilitation training of skilled movements, cortical representation of the paretic muscles is increased on the contra-lesional hemisphere in comparison to animals that did not receive training (Nudo et al., 1996). This increase in cortical representation was accompanied by improved motor function. Additionally, locomotor training post-stroke can lead to an increase in the number of modules, even in most severely impaired persons with two modules (Routson et al., 2013). Although contra-lesional CRP based control is associated with poor motor function and often considered maladaptive, it is possible that for some severely impaired persons it is the best avenue to motor recovery, which could be maximized with compensatory CRP based control by implementing a more intensive rehabilitation paradigm. Therefore, upregulating contra-lesional premotor cortex to facilitate contra-lesional CRP alongside conventional gait rehabilitation exercises in severely impaired persons with stroke is promising and needs further investigation.

Fewer modules were also linked to larger bilateral surface areas, likely demonstrating a more generalized control for leg muscles, as would be expected with a CRP-based control in comparison to a precise CST-based muscle control. It has been shown previously that representation of muscles can change in ipsi-lesional as well as contra-lesional cortex after a stroke (Grefkes and Ward, 2014). Animal research shows that the corticoreticular-reticulospinal-spinal interneuronal network has bilateral projections at brainstem and spinal cord levels and modulates the flexor and extensor muscle coordination at different phases of a gait cycle during walking (Matsuyama et al., 2004, Drew, 1991, Kably and Drew, 1998, Takakusaki et al., 2016). Therefore, the tendency towards mass flexion and extension motor control patterns observed in persons with fewer modules paired with a larger surface area may be indicative of more bilateral CRP-based control. Additionally, larger surface areas were also observed for non-paretic muscles in persons with two modules, suggesting the reorganization of non-paretic muscle cortical representations after stroke.

Understanding the mechanisms underlying ipsi-lesional vs. contra-lesional control is needed to guide neuromodulation interventions aimed at improving recovery. A previous study has shown that inhibitory tDCS to the contra-lesional M1 results in upper extremity functional gains in persons with mild CST damage compared to those with severe CST damage (Bradnam et al., 2012). Whereas, inhibition of the contra-lesional premotor cortex is disruptive of paretic upper extremity movements in severely impaired persons with stroke (Bestmann et al., 2010, Johansen-Berg et al., 2002, Mohapatra et al., 2016, Sankarasubramanian et al., 2017b). Cross-sectional studies for upper extremity rehabilitation have revealed that upregulation of contra-lesional premotor cortex to facilitate contra-lesional CRP in severely impaired persons with stroke and downregulation of contra-lesional M1 to facilitate ipsi-lesional CST and CRP in mild to moderate impairment results in improved upper extremity function (Lin et al., 2025, Sankarasubramanian et al., 2017a). However, a recent RCT revealed that 6-weeks of upregulation of contra-lesional premotor cortex to facilitate contra-lesional CRP in severely impaired persons based on their upper extremity function, did not show significant differences in hand motor function compared to upregulation of ipsi-lesional M1 to facilitate ipsi-lesional CST (Li et al., 2026). Additionally, functional gains were more likely for participants with presence of MEP on the lesioned hemisphere at baseline. Therefore, it appears that a significant increase in contra-lesional CRP-based control occurs after severe ipsi-lesional CST and CRP damage, however, whether one would benefit from targeting contra-lesional or ipsi-lesional cortex should not be based just on the status of functional impairment level but should also include sensitive physiological measures such as motor mapping to determine the neuromodulation target. Therefore, the proposed work in the current study is a much-needed first step to guide neuromodulation interventions to improve locomotor recovery.

This study provides novel preliminary information regarding the reorganization of cortical control of walking and muscle coordination that could have significant future implications for identifying a subject-specific target for neuromodulation. However, some methodological considerations warrant discussion. Although we did see between-group differences in cortical reorganization, a major limitation of the current experiment is the small sample size. The results of this pilot study were based upon data from five healthy persons and eight persons with stroke, with only two that had severely impaired muscle coordination presented as two modules. We have reported the 95% confidence interval and effect size of all outcomes for transparency. Another limitation is that motor threshold was determined using the paretic TA and applied uniformly to record responses across all muscles. This approach was chosen to reduce data collection time and minimize participant burden in persons with stroke. We chose TA as our primary outcome measure because it is a well-established surrogate for assessing lower-limb muscle function. However, as motor thresholds can vary across muscles, responses from muscles other than TA may be less reliable and should be interpreted with caution.

In conclusion this pilot study revealed that TMS motor mapping during standing is a feasible method to evaluate the reorganization of cortical control for leg muscles. Understanding the relationship between number of modules and reorganized cortical control of paretic leg muscles in persons with stroke will support the development of a novel approach to gain specific insights on role of motor map characteristics post-stroke in the ability to activate independent modules for walking. Our preliminary results from this study suggest that severely impaired persons with two modules likely rely on the contra-lesional hemisphere, but further investigation is needed to understand whether they would benefit from upregulating contra-lesional premotor cortex. Further studies are needed to confirm the findings from the current pilot study in a larger sample size. Additionally, whether downregulation of contra-lesional M1 or upregulation of ipsi-lesional M1 would facilitate recovery in mild and moderate lower extremity impairment is unclear. Future studies are needed to further investigate this relationship.

## AUTHORS CONTRIBUTIONS

SS, SK, MB, and JK have developed the concept and design of the study. SS, JC, BS, and JK, have been involved with acquisition of data. SS, JC, and JK have analyzed the data. SS, JC, BS, JK, KH, MB, and SK have interpreted the results. SS, JC, BS, JK, KH, MB, and SK have drafted the manuscript. All co-authors have revised the manuscript critically to improve intellectual content and approved the final manuscript.

## ACKNOWLEDGMENTS

The authors would like to thank Heather Knight and Christian Finetto at the Medical University of South Carolina for helping with the data analysis.

## DATA AVAILABILITY STATEMENT

The raw data supporting the conclusions of this article will be made available by the authors upon reasonable request.

## REFERENCES

Allen, J. L. & Neptune, R. R. 2012. Three-dimensional modular control of human walking. Journal of biomechanics, 45, 2157–2163.

Bestmann, S., Swayne, O., Blankenburg, F., Ruff, C. C., Teo, J., Weiskopf, N., Driver, J., Rothwell, J. C. & Ward, N. S. 2010. The role of contralesional dorsal premotor cortex after stroke as studied with concurrent TMS-fMRI. The Journal of Neuroscience, 30, 11926–11937.

Bowden, M. G., Clark, D. J. & Kautz, S. A. 2010. Evaluation of abnormal synergy patterns poststroke: relationship of the Fugl-Meyer Assessment to hemiparetic locomotion. Neurorehabil Neural Repair, 24, 328–37.

Bradnam, L. V., Stinear, C. M., Barber, P. A. & Byblow, W. D. 2012. Contralesional hemisphere control of the proximal paretic upper limb following stroke. Cerebral Cortex, 22, 2662–2671.

Clark, D. J., Ting, L. H., Zajac, F. E., Neptune, R. R. & Kautz, S. A. 2010. Merging of healthy motor modules predicts reduced locomotor performance and muscle coordination complexity post-stroke. J Neurophysiol, 103, 844–57.

Di Pino, G., Pellegrino, G., Assenza, G., Capone, F., Ferreri, F., Formica, D., Ranieri, F., Tombini, M., Ziemann, U., Rothwell, J. C. & Di Lazzaro, V. 2014. Modulation of brain plasticity in stroke: a novel model for neurorehabilitation. Nat Rev Neurol, 10, 597–608.

Drew, T. 1991. Functional organization within the medullary reticular formation of the intact unanesthetized cat. III. Microstimulation during locomotion. Journal of neurophysiology, 66, 919–938.

Edwards, D. J., Liu, C. Y., Dunning, K., Fregni, F., Laine, J., Leiby, B. E., Rogers, L. M. & Harvey, R. L. 2023. Electric field navigated 1-Hz rTMS for poststroke motor recovery: the E-FIT randomized controlled trial. Stroke, 54, 2254–2264.

Emara, T., Moustafa, R., Elnahas, N., Elganzoury, A., Abdo, T., Mohamed, S. & Eletribi, M. 2010. Repetitive transcranial magnetic stimulation at 1Hz and 5Hz produces sustained improvement in motor function and disability after ischaemic stroke. European journal of neurology, 17, 1203–1209.

Gerber, M. B., Mclean, A. C., Stephen, S. J., Chalco, A. G., Arshad, U. M., Thickbroom, G. W., Silverstein, J., Tsagaris, K. Z., Kuceyeski, A., Friel, K., Santos, T. E. G. & Edwards, D. J. 2019. NeuroMeasure: A Software Package for Quantification of Cortical Motor Maps Using Frameless Stereotaxic Transcranial Magnetic Stimulation. Front Neuroinform, 13, 23.

Grefkes, C. & Ward, N. S. 2014. Cortical reorganization after stroke: how much and how functional? The Neuroscientist, 20, 56–70.

Harvey, R. L., Edwards, D., Dunning, K., Fregni, F., Stein, J., Laine, J., Rogers, L. M., Vox, F., Durand-Sanchez, A., Bockbrader, M., Goldstein, L. B., Francisco, G. E., Kinney, C. L., Liu, C. Y. & *, N. T. I. 2018. Randomized Sham-Controlled Trial of Navigated Repetitive Transcranial Magnetic Stimulation for Motor Recovery in Stroke. Stroke, 49, 2138–2146.

Johansen-Berg, H., Rushworth, M. F., Bogdanovic, M. D., Kischka, U., Wimalaratna, S. & Matthews, P. M. 2002. The role of ipsilateral premotor cortex in hand movement after stroke. Proceedings of the National Academy of Sciences, 99, 14518–14523.

Kably, B. & Drew, T. 1998. Corticoreticular pathways in the cat. II. Discharge activity of neurons in area 4 during voluntary gait modifications. Journal of neurophysiology, 80, 406-424.

Kakuda, W., Abo, M., Watanabe, S., Momosaki, R., Hashimoto, G., Nakayama, Y., Kiyama, A. & Yoshida, H. 2013. High-frequency rTMS applied over bilateral leg motor areas combined with mobility training for gait disturbance after stroke: a preliminary study. Brain Injury, 27, 1080–1086.

Kindred, J. H., Finetto, C., Cash, J. J. & Bowden, M. G. 2021. Standing neurophysiological assessment of lower extremity muscles post-stroke. *JoVE (Journal of Visualized Experiments)*, e62601.

Kindred, J. H., Wonsetler, E. C., Charalambous, C. C., Srivastava, S., Marebwa, B. K., Bonilha, L., Kautz, S. A. & Bowden, M. G. 2020. Individualized Responses to Ipsilesional High-Frequency and Contralesional Low-Frequency rTMS in Chronic Stroke: A Pilot Study to Support the Individualization of Neuromodulation for Rehabilitation. Front Hum Neurosci, 14, 578127.

Lewallen, L. K., Srivastava, S., Kautz, S. A. & Neptune, R. R. 2021. Assessment of turning performance and muscle coordination in individuals post-stroke. J Biomech, 114, 110113.

Li, X., Widina, M., Liu, J., O’laughlin, K., Barden, E., Lin, Y.-L., Sakaie, K., Cunningham, D. A., Wang, X. & Uchino, K. 2026. Repetitive Transcranial Magnetic Stimulation of the Contralesional Dorsal Premotor Cortex for Upper Extremity Motor Improvement in Severe Stroke: A Pilot Randomized Clinical Trial. American Journal of Physical Medicine & Rehabilitation, 105, S64–S73.

Lin, Y. L., Potter-Baker, K. A., Sankarasubramanian, V., Cunningham, D. A., Li, M., O’laughlin, K., Conforto, A. B., Wang, X., Sakaie, K., Knutson, J., Machado, A. G. & Plow, E. B. 2025. Stratification algorithm for repetitive TMS in stroke (START): Results from an exploratory crossover study. J Neurol Sci, 473, 123478.

Matsuyama, K., Mori, F., Nakajima, K., Drew, T., Aoki, M. & Mori, S. 2004. Locomotor role of the corticoreticular–reticulospinal–spinal interneuronal system. Progress in brain research, 143, 239–249.

Mcgowan, C. P., Neptune, R. R., Clark, D. J. & Kautz, S. A. 2010. Modular control of human walking: Adaptations to altered mechanical demands. J Biomech, 43, 412–9.

Mohapatra, S., Harrington, R., Chan, E., Dromerick, A. W., Breceda, E. Y. & Harris-Love, M. 2016. Role of contralesional hemisphere in paretic arm reaching in patients with severe arm paresis due to stroke: a preliminary report. Neuroscience letters, 617, 52–58.

Naoyuki, N., Tada, T., Toshima, M., Chuma, T., Matsuo, Y. & Ikoma, K. 2008. Inhibition of the unaffected motor cortex by 1 Hz repetitive transcranical magnetic stimulation enhances motor performance and training effect of the paretic hand in patients with chronic stroke. Journal of rehabilitation medicine, 40, 298–303.

Neptune, R. R., Clark, D. J. & Kautz, S. A. 2009. Modular control of human walking: a simulation study. J Biomech, 42, 1282–7.

Nudo, R. J., Wise, B. M., Sifuentes, F. & Milliken, G. W. 1996. Neural substrates for the effects of rehabilitative training on motor recovery after ischemic infarct. Science, 272, 1791–1794.

Peng, X., Srivastava, S., Sutton, F., Zhang, Y., Badran, B. W. & Kautz, S. A. 2024. Compensatory increase in ipsilesional supplementary motor area and premotor connectivity is associated with greater gait impairments: a personalized fMRI analysis in chronic stroke. Frontiers in Human Neuroscience, 18, 1340374.

Routson, R. L., Clark, D. J., Bowden, M. G., Kautz, S. A. & Neptune, R. R. 2013. The influence of locomotor rehabilitation on module quality and post-stroke hemiparetic walking performance. Gait & posture, 38, 511–517.

Sankarasubramanian, V., Machado, A. G., Conforto, A. B., Potter-Baker, K. A., Cunningham, D. A., Varnerin, N. M., Wang, X., Sakaie, K. & Plow, E. B. 2017a. Inhibition versus facilitation of contralesional motor cortices in stroke: Deriving a model to tailor brain stimulation. Clin Neurophysiol, 128, 892–902.

Sankarasubramanian, V., Machado, A. G., Conforto, A. B., Potter-Baker, K. A., Cunningham, D. A., Varnerin, N. M., Wang, X., Sakaie, K. & Plow, E. B. 2017b. Inhibition versus facilitation of contralesional motor cortices in stroke: deriving a model to tailor brain stimulation. Clinical Neurophysiology, 128, 892–902.

Schlaug, G., Cassarly, C., Feld, J. A., Wolf, S. L., Rowe, V. T., Fritz, S., Chhatbar, P. Y., Shinde, A., Su, Z. & Broderick, J. P. 2025. Safety and efficacy of transcranial direct current stimulation in addition to constraint-induced movement therapy for post-stroke motor recovery (TRANSPORT2): a phase 2, multicentre, randomised, sham-controlled triple-blind trial. The Lancet Neurology, 24, 400–412.

Srivastava, S., Kao, P. C., Reisman, D. S., Higginson, J. S. & Scholz, J. P. 2016. Coordination of muscles to control the footpath during over-ground walking in neurologically intact individuals and stroke survivors. Exp Brain Res, 234, 1903–1914.

Srivastava, S., Seamon, B. A., Marebwa, B. K., Wilmskoetter, J., Bowden, M. G., Gregory, C. M., Seo, N. J., Hanlon, C. A., Bonilha, L. & Brown, T. R. 2022. The relationship between motor pathway damage and flexion-extension patterns of muscle co-excitation during walking. Frontiers in Neurology, 13, 968385.

Takakusaki, K., Chiba, R., Nozu, T. & Okumura, T. 2016. Brainstem control of locomotion and muscle tone with special reference to the role of the mesopontine tegmentum and medullary reticulospinal systems. Journal of neural transmission, 123, 695–729.

Talelli, P., Wallace, A., Dileone, M., Hoad, D., Cheeran, B., Oliver, R., Vandenbos, M., Hammerbeck, U., Barratt, K., Gillini, C., Musumeci, G., Boudrias, M. H., Cloud, G. C., Ball, J., Marsden, J. F., Ward, N. S., Di Lazzaro, V., Greenwood, R. G. & Rothwell, J. C. 2012. Theta burst stimulation in the rehabilitation of the upper limb: a semirandomized, placebo-controlled trial in chronic stroke patients. Neurorehabil Neural Repair, 26, 976–87.

Thickbroom, G., Byrnes, M. & Mastaglia, F. 1999. A model of the effect of MEP amplitude variation on the accuracy of TMS mapping. Clinical neurophysiology, 110, 941–943.

Unger, R. H., Lowe, M. J., Beall, E. B., Bethoux, F., Jones, S. E., Machado, A. G., Plow, E. B. & Cunningham, D. A. 2023. Stimulation of the premotor cortex enhances interhemispheric functional connectivity in association with upper limb motor recovery in moderate-to-severe chronic stroke. Brain Connectivity, 13, 453–463.

Wang, R.-Y., Tseng, H.-Y., Liao, K.-K., Wang, C.-J., Lai, K.-L. & Yang, Y.-R. 2012. rTMS combined with task-oriented training to improve symmetry of interhemispheric corticomotor excitability and gait performance after stroke: a randomized trial. Neurorehabilitation and neural repair, 26, 222–230.

